# Sex-dependent timing of tactile recovery after ischemic stroke

**DOI:** 10.64898/2026.12.09.772744

**Authors:** Rawan Fakhreddine, Maggie Monahan, Jonah W. Henderson, Y. Kate Hong

## Abstract

Recovery from ischemic stroke is strongly influenced by the timing of rehabilitation, which is most effective during the post-stroke critical window—a limited period of heightened responsiveness to rehabilitation after injury. The biological factors that shape the duration of the recovery window remain poorly understood. Somatosensory deficits after stroke are common and can limit motor recovery, making it important to define the mechanisms that support tactile recovery independent of skilled motor coordination. Here, we developed a mouse model of tactile rehabilitation after ischemic injury to the primary somatosensory cortex (S1). Mice were trained to perform a whisker-mediated tactile detection task, and ischemic injury was targeted to S1 with photothrombosis to assess functional recovery. Consistent with previous studies, recovery was time-dependent, with early retraining after stroke yielding stronger recovery than after longer periods of rest. Strikingly, the duration of the recovery-permissive window was sex-dependent. When retraining began the day after S1 injury, both males and females recovered similarly. However, when retraining was delayed by 7 days, only females recovered within five retraining sessions, whereas males showed little evidence of recovery over the same period. Pharmacologically blocking estrogen receptor signaling in females in the 7-day rest group prevented recovery, suggesting that estrogen receptor signaling is required for the extended recovery window observed in females. Together, these results indicate that estrogen signaling contributes to sex-dependent differences in the timing of post-stroke recovery and suggest that sex-dependent biological factors may be important for establishing more effective, individualized rehabilitation strategies.

## Introduction

After ischemic injury, the capacity for functional recovery is strongly influenced by the timing of rehabilitation. Numerous studies have focused on defining the post-stroke critical window—a limited period of heightened responsiveness to rehabilitation after stroke^1–5^. However, results have been inconsistent regarding the timing and duration of the critical window, some studies concluding that early intervention can improve recovery, while other studies reporting counterproductive effects^6–16^. One potentially overlooked factor is biological sex, as many preclinical studies have been restricted to male subjects to minimize variability^3,14–17^. It is well established that biological sex can influence the risk of stroke, as well as the extent of post-stroke impairment and recovery^18–25^, but how sex differences shape the duration of the post-stroke recovery window remains unknown.

The role of estrogen in stroke has been a major focus of interest, stemming from reports that postmenopausal females are at higher risk of stroke and have poorer recovery outcomes compared to pre-menopause and age-matched males^21,26^. Preclinical studies indicate that estrogen levels are correlated with smaller infarct sizes and decreased behavioral impairment^27–31^. However, results from clinical trials of hormone therapy have not demonstrated consistent protection against stroke and, under some conditions, showed an increased risk of stroke in postmenopausal women^32–34^. Although much of this work has focused on the role of estrogen in stroke risk and acute neuroprotection, whether estrogen signaling influences the duration of the post-stroke critical window for rehabilitation remains poorly understood.

To determine how biological sex and estrogen receptor signaling shape the post-stroke recovery window, we developed a mouse model of tactile rehabilitation following targeted photothrombosis (PT) in the primary somatosensory cortex (S1). Although post-stroke rehabilitation is focused on motor recovery, somatosensory deficits are common and can independently influence motor recovery^35^. The anatomically well-defined organization of whisker S1, together with the ability to precisely control tactile stimulation and quantify psychometric performance without requiring skilled motor coordination, makes the whisker system particularly well-suited for studying experience-dependent sensory recovery.

Consistent with previous studies of post-stroke motor recovery^8–10,15^, recovery of tactile function after stroke was time-dependent, with early sensory retraining yielding greater recovery than delayed retraining. Strikingly, the duration of the recovery-permissive window differed between sexes. Females maintained the capacity for recovery longer than males, and this prolonged responsiveness to rehabilitation depended on estrogen receptor signaling. Together, our findings identify biological sex and estrogen receptor signaling as key determinants of the temporal window for post-stroke rehabilitation.

## Materials and Methods

### Animals

All animal procedures complied with the National Institutes of Health Guide for the Care and Use of Laboratory Animals and were approved by the Institutional Animal Care and Use Committee (IACUC) at Carnegie Mellon University. A total of 58 adult mice (32 females, 26 males; C57BL/6J, JAX # 000664) were used in this study. Individual animal characteristics, including sex, age at photothrombotic lesion or sham surgery, and experimental group assignment, are provided in Supplemental Table 1. Mice were P90-200 at the onset of training and had a median age of P170 [149, 201] (interquartile range [Q1, Q3]) at the time of photothrombotic lesion or sham surgery. The overall age at surgery did not differ significantly between males and females (males, P164 [147, 180]; females, P175 [150 211]; p = 0.113, two-sided Wilcoxon rank-sum test; median [Q1, Q3]), or within any experimental group (Supplemental Table 1). One male mouse participated in both the 1-day sham and 14-day lesion experiments, and a second male mouse participated in both the 1-day sham and 14-day sham experiments.

### Headplate implantation

Animals were deeply anesthetized with isoflurane, the fur on the scalp was removed with depilatory cream. The skin was cleaned with 3 rounds of 70% ethanol and betadine before an incision was made to expose the skull. Cyanoacrylate was applied to the exposed skull and the headplate was implanted with dental cement. Animals were returned to their home cage and provided with a running wheel for environmental enrichment for the remainder of the experiment. Animals were given 3-5 days to recover before behavioral training.

### Behavioral training on tactile detection task

Mice were trained on a Go/No-go, whisker-mediated tactile detection task^36,37^ (**Figure 1A**). Mice were gradually habituated to head fixation and trained to lick when they detected a downward deflection of a single (C2) whisker for a water reward (Go) or withhold licking if no stimulus was detected (No-go). The intertrial-interval was randomized between 3 and 4 seconds, and no cues were given to indicate trial start. Licking was detected by an infrared sensor. Mice were required to withhold licking for at least 1s before each trial would start. A whisker stimulus was delivered 0.5s after the start of the trial (**Figure 1B**). The right C2 whisker was deflected downward using an electromagnetic pulse (single 25-ms Gaussian pulse) applied to a magnetic bar attached to the whisker as previously described^36,38^. A broad range of stimulus amplitudes was delivered, 0, 2, 4, 6, and 10 arbitrary units (AU), where amplitude 10 was calibrated to approximately 30° (1150 °/s) at the start of each session. Whisker movement was recorded with high-speed videography (500 fps, Basler) and tracked using DeepLabCut^38,39^ to quantify precise whisker movement and whisker deflection angles for each trial (**Figure 1C**). The proportions of trials with stimulus amplitudes of 0, 2, 4, 6, and 10 AU were 33%, 11%, 11%, 11%, and 33%, respectively, in randomized sequence across trials. Mice underwent a maximum of one behavioral session per day. Percent correct performance was calculated as: (average hit rate + (1-false alarm rate)) / 2 x 100; where hit rate was calculated by averaging the hit rates across stimulus amplitudes, with each amplitude weighted equally. Mice were first trained to discriminate between amplitudes 0 vs. 10, which they learned with a median of 7 sessions (**Supplemental Figure 1A**, n = 58 mice), where learning was defined here as ≥ 75% correct performance for 2 consecutive sessions. The stimulus amplitude was calibrated before each test session to ensure consistency (**Figure 1C**). Once mice learned to discriminate between amplitudes 0 and 10, intermediate stimulus amplitudes were added, and animals continued to train until performance again stabilized. Learning was defined as performance above 75% correct for 2 consecutive sessions.

**Figure 1.**
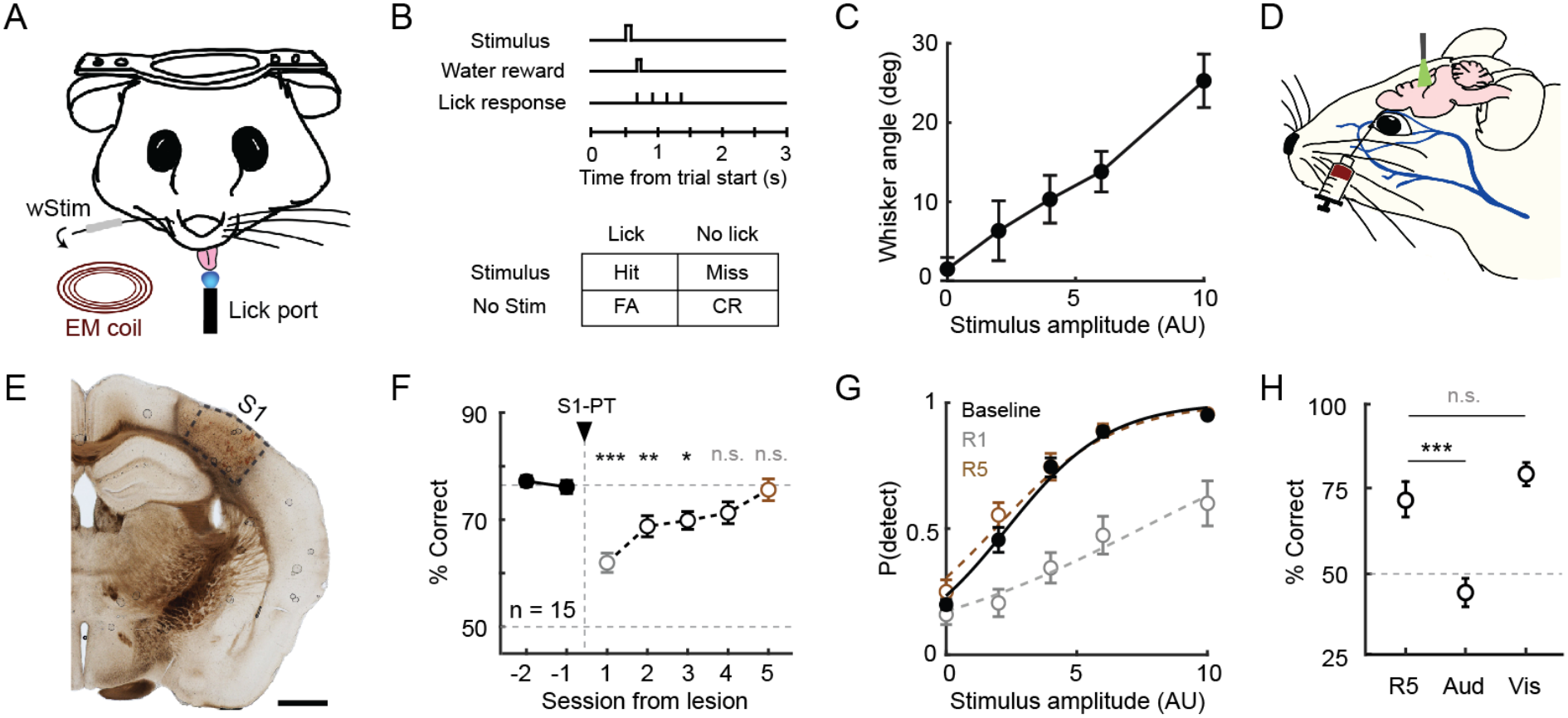
Recovery of tactile detection behavior after photothrombosis in S1. **A,** Illustration of the Go/No-go whisker-mediated tactile detection task. Head-fixed mice were trained to report the detection of a whisker deflection by licking a water port for a drop of water. A single (C2) whisker was deflected at various amplitudes by applying an electromagnetic pulse to deflect a magnetic bar attached to the whisker. **B,** Trial structure (top) and reward contingencies (bottom). **C,** Quantified whisker deflection angles for each stimulus amplitude (0-10 arbitrary units (AU)); n = 15 mice, 1 session per mouse. **D,** Photothrombotic (PT) stroke was induced by retroorbital injection of Rose Bengal followed by 542nm laser illumination targeted to the whisker S1. An example of the resulting lesion encompassing the entirety of the barrel cortex is shown in **E**; scale bar = 1mm. **F,** Behavioral performance (% correct) across two sessions pre-lesion and 5 retraining days post-lesion (R1-R5). Performance returned to baseline within 4 days post-lesion (R1-R5, p = 3.10 x 10^-4^, 0.010, 0.027, 0.075, 1.00, respectively; two-sided Wilcoxon signed-rank test with Bonferroni correction). **G,** Logistic fits of the average probability of detection (P(detect)) across stimulus amplitudes for baseline (average of pre-lesion sessions 1 and 2), post-lesion retraining day 1 (R1) and R5. **H,** Control experiments testing reliance on alternative sensory modalities. Performance on the final retraining day (R5) was compared with an auditory control session (electromagnetic coil activation without whisker stimulation, p = 3.00 x 10^-5^); or a visual occlusion session (p = 0.232; two-sided Wilcoxon signed-rank test, Bonferroni corrected for 2 groups). All data are shown as mean ± SEM; *p < 0.05, **p<0.01, ***p<0.001; n.s.: p ≥ 0.05.

### Photothrombotic lesioning of S1

Once mice reached learning criteria on the full task, whisker S1 was targeted for photothrombosis (PT, **Figure 1D**)^40–42^. The procedure was optimized to produce a lesion size of 2.5-3 mm in diameter, encompassing an area substantially larger than the C2 whisker representation (∼250-µm diameter) in S1, and extending across multiple neighboring barrel columns, while sparing subcortical structures. Mice were deeply anesthetized under isoflurane. The dental cement was thinned over the left S1, contralateral to the whisker stimulus (3.5mm lateral, 1.5mm posterior to Bregma), and an optic fiber (200-µm diameter, 0.39 NA, Thorlabs) was placed over the skull. Rose Bengal (Sigma-Aldrich #330000; 50 µl of 15 mg/mL in sterile saline) was administered via retro-orbital injection on the animal’s right side. After allowing 6 min for diffusion of the dye, 542 nm laser illumination (20 mW) was applied through the optic fiber for 4 min. Black nail polish was applied over the skull and dental cement to shield the brain from further light exposure after surgery. An example of a PT lesion is shown in **Figure 1E**. For sham-lesion controls, mice underwent the same surgical procedure and timing, with retro-orbital injection of saline and thinning of the dental cement and skull. The optic fiber was positioned over the skull, but no laser illumination was applied. The median age at the time of PT was P169 [148, 194] ([Q1, Q3]).

### Behavioral retraining for tactile recovery after PT

Baseline performance was tested for two consecutive days prior to PT. After the second baseline session, S1 was targeted for PT. Mice were retrained for five consecutive days (R1-R5), with one behavioral session per day, beginning either the day after stroke (0-day rest), or following 7 or 14 days of rest. Behavioral impairment was assessed on the first retraining day (R1) and recovery on R5. For the 7-day and 14-day rest groups, animals were given ad libitum water during the rest period until water restriction began 2 days before retraining (R1) to ensure task motivation. Body weights were recorded after each session to monitor animal health.

### Auditory and visual controls after post-stroke recovery

To confirm that behavioral recovery was not due to compensation with other sensory modalities, separate auditory and visual control experiments were performed. For auditory controls, the magnetic bar was replaced with a non-magnetic aluminum bar, and the electromagnetic coil was activated without whisker stimulation, thereby preserving potential coil-associated auditory cues. For visual controls, a blinder was positioned in front of the right eye to block visualization of whisker movement.

### Estrogen antagonist (ICI) administration

To block estrogen signaling, we treated animals with a selective estrogen receptor antagonist and degrader (SERD), ICI 182,780 (ICI, 10 µg dissolved in 0.1 mL of 10% ethanol and 90% sesame oil; Sigma-Aldrich # 5310420001). Daily subcutaneous injections of ICI were given to mice for 17 consecutive days: 5 days prior to lesioning, 7 days of rest, and 5 days of retraining (**Figure 4A**). Injections were performed under isoflurane anesthesia to facilitate consistent targeting and injection volume in the absence of movement.

### Data analysis

Behavioral data were collected using Arduino and Processing 3.0 software and analyzed with custom scripts in MATLAB. Baseline performance was defined for each mouse as the average percentage of correct responses (% correct) across the two pre-lesion sessions (bsl-1, bsl-2). Post-lesion performance on each retraining day (R1-R5) was expressed as the percentage change from baseline, calculated as: (performance – baseline performance) / baseline performance x 100. As an additional measure of performance, the probability of detection (P(detect)) across stimulus amplitudes was analyzed (# lick trials / # trials for each stimulus amplitude). For visualization, psychometric curves were generated by fitting logistic functions to the average P(detect) at each stimulus amplitude. Detection sensitivity (d’), was calculated as the difference between the z-transformed hit and false alarm rates, with log-linear correction applied to avoid extreme proportions (adjusted hit rate = (number of hit trials + 0.5) / (number of stimulus trials + 1)). Parameters derived from logistic fits, such as detection threshold and psychometric slope, were not used as primary outcome measures because post-lesion performance often did not span a sufficient range for reliable parameter estimation (e.g., at R1, P(detect) did not reach 0.5 even at the strongest stimulus amplitude).

### Histology

Mice were perfused 2-3 days after completing the five-day retraining period. Consequently, the time between PT and perfusion differed among the 0-, 7-, and 14-day rest groups. Mice were deeply anesthetized under isoflurane and intracardially perfused with phosphate buffer (PB) followed by 4% paraformaldehyde (PFA) in PB. Brains were postfixed in PFA overnight and incubated in 30% sucrose/PB solution for 24-48h at 4°C. A freezing microtome (Epredia HM450) was used to slice 100-µm sections in the coronal plane. Sections were mounted on slides with mounting medium (Vectashield) and sealed with clear nail polish before imaging under an epifluorescence or brightfield microscope (Olympus DP80, 2x, 0.08 NA or 4x, 0.13 NA air objective lenses).

### Lesion quantification and exclusion criteria

Lesion size was quantified using ImageJ. A region of interest (ROI) was selected to outline the lesion and included all visibly discolored tissue in the brightfield image. Lesion volume was calculated by multiplying each lesion area by the thickness of the slice (100 µm) and summing over the extent of the lesion. Animals with lesions that extended below S1 (e.g., into the striatum) were excluded from the study. Histological images were scored by 2 individuals blinded to animal identity and behavioral outcome as previously described^43^. In total, 3 males and 4 females were excluded based on these criteria. The lesion locations and sizes of all PT-lesioned animals included in the study are shown in **Supplemental Figure 2** and **Figure 4**.

### Immunohistochemistry and fluorescence quantification

For antibody staining, sections were first incubated in blocking buffer (4% Normal goat serum, 0.1% Triton-X in phosphate buffer) for 1hr followed by primary antibody solution (anti-glial fibrillary acidic protein (GFAP) antibody conjugated to Alexa Fluor 488; Thermofisher A-21294) for 48h at 4C. Sections were stained with DAPI and rinsed with PB. GFAP staining was used to assess reactive astrogliosis in the thalamus, as an indicator of secondary thalamic degeneration after S1 damage. GFAP fluorescence was quantified as pixel intensity within a rectangular region of interest (ROI) drawn in both ipsi- and contralesional somatosensory thalamus (VPM and POm), where the greatest GFAP signal was observed. Sections were aligned to the coronal plates of the Allen Reference Atlas: Mouse Brain (atlas.brain-map.org)^44^ and The Mouse Brain in Stereotaxic Coordinates (3^rd^ edition)^45^ and three sections surrounding the PT target area -1.5mm posterior to Bregma were used for quantification (spanning 300 µm). Pixel intensity was quantified using ImageJ software. The mean pixel intensity of ROIs across 3 coronal brain slices of the ipsilesional thalamus were normalized to the corresponding ROI of the undamaged contralesional thalamus ([ipsi – contra] / contra) to quantify relative GFAP immunofluorescence intensity.

### Statistics

Normality was assessed using the Lilliefors test. Statistical comparisons were performed using two-sided Wilcoxon signed-rank tests for paired data and two-sided Wilcoxon rank-sum tests for independent groups. Bonferroni correction was applied for multiple comparisons. Statistical significance was defined as p < 0.05. Lesion size and performance correlations were quantified with two-sided Spearman correlation tests. To compare recovery trajectories between males and females across rest groups, we fitted linear mixed-effects models (LMEs) to the percentage change from baseline performance across R1-R5. In the full LME, rest group, session, sex, and their interactions were included as fixed effects, with mouse included as a random intercept. To determine sex-dependent recovery within each rest group, separate models were fitted for the 0- and 7-day rest groups with sex, session, and their interaction as fixed effects.

## Results

### Functional recovery of tactile detection after photothrombosis in S1

The post-stroke critical window for rehabilitation has been extensively studied for motor recovery^3–15^, but whether tactile recovery is similarly time-sensitive is unclear^35^. Previous studies in rodents and non-human primates using cortical ablation have shown that tactile detection can recover after S1 ablation, although fine discrimination of tactile features remains impaired^43,46–50^. However, it has not been systematically determined whether the timing of retraining after S1 ablation alters the recovery outcome. Furthermore, unlike the tissue ablation used in most tactile behavior studies, ischemic injury triggers excitotoxicity and vascular, inflammatory, and oxidative processes. To directly determine whether tactile recovery after ischemic injury is dependent on rehabilitation timing, we first developed an ischemic stroke and tactile recovery model in mice.

We trained head-fixed mice to perform a whisker-mediated tactile detection task^36,38^ (**Figure 1A, B**). Mice learned to report detection of a whisker stimulus applied to a single whisker by licking a water port (Go) to receive a water reward or withhold licking on no-stimulus trials (No-go). To assess psychometric performance, we used a broad range of stimulus amplitudes (0 -10 arbitrary units (AU)), where the maximum stimulus amplitude was calibrated to ∼30° (1150 °/sec, **Figure 1C**). Once animals learned the task (defined as 2 consecutive sessions of above 75% correct performance), whisker S1 was targeted for photothrombosis (PT) (**Figure 1D, E**). PT induces occlusion of the targeted blood vessels (thrombosis) and ischemia, and has been shown to closely mimic the cascade of events following ischemic stroke, such as platelet aggregation and clot formation that result in ischemia and the consequent inflammatory and oxidative responses^40^.

On the first day after S1-targeted PT, we began retraining over five consecutive days (R1-R5). On R1, tactile detection performance was significantly impaired but gradually recovered across retraining days. By R4, behavioral performance was no longer significantly different from pre-lesion baseline levels (**Figure 1F**, difference from average baseline performance (2 sessions pre-lesion): R1, ***p = 3.10 x 10^-4^; R2, **p = 0.010; R3, *p = 0.027; R4, p = 0.075; R5, p = 1; n = 15 mice; two-sided Wilcoxon signed-rank test with Bonferroni correction). Impaired performance on R1 was not attributable to general task disengagement or nonspecific licking, as animals continued to respond to stronger whisker stimuli and maintained similar false alarm rates (probability of detection (P(detect)) at amplitude 0; **Figure 1G**, baseline vs. R1, p = 0.470, two-sided Wilcoxon signed-rank test).

To determine whether behavioral recovery could be due to compensation using other sensory modalities, we performed auditory and visual control experiments. Removing whisker stimulation while preserving potential auditory cues associated with activation of the electromagnetic coil significantly impaired performance, which dropped to chance (**Figure 1H**, 47.4 ± 1.05% mean ± SEM; R5 vs. auditory control, p = 3.00 x 10^-5^, two-sided Wilcoxon signed-rank test with Bonferroni correction). Blocking visual access to the whisker stimulus with a blinder had no significant effect on performance (**Figure 1H**, 77.6 ± 0.58%; mean ± SEM; p = 0.232, two-sided Wilcoxon signed-rank test with Bonferroni correction). These results suggest that the behavioral recovery on the tactile detection task was not due to reliance on auditory or visual cues.

Thus, ischemic stroke in S1 initially impaired tactile detection behavior, but subjects largely recovered to baseline levels when retraining began the day after PT.

### Delayed retraining reduces tactile recovery following S1 photothrombosis

We next asked whether tactile recovery was dependent on the timing of retraining after S1 lesions. Previous studies using a mouse model of motor recovery after PT in motor cortex demonstrated that male mice retrained on a skilled reach-to-grasp task within one day after lesioning fully recovered within a few sessions, whereas retraining after a 7-day rest period resulted in minimal recovery, despite several weeks of continued retraining^10,51^. To determine whether tactile recovery has a similar time-sensitive window, we compared recovery in mice retrained after rest periods of 0, 7, or 14 days after S1 lesions (**Figure 2A**).

**Figure 2.**
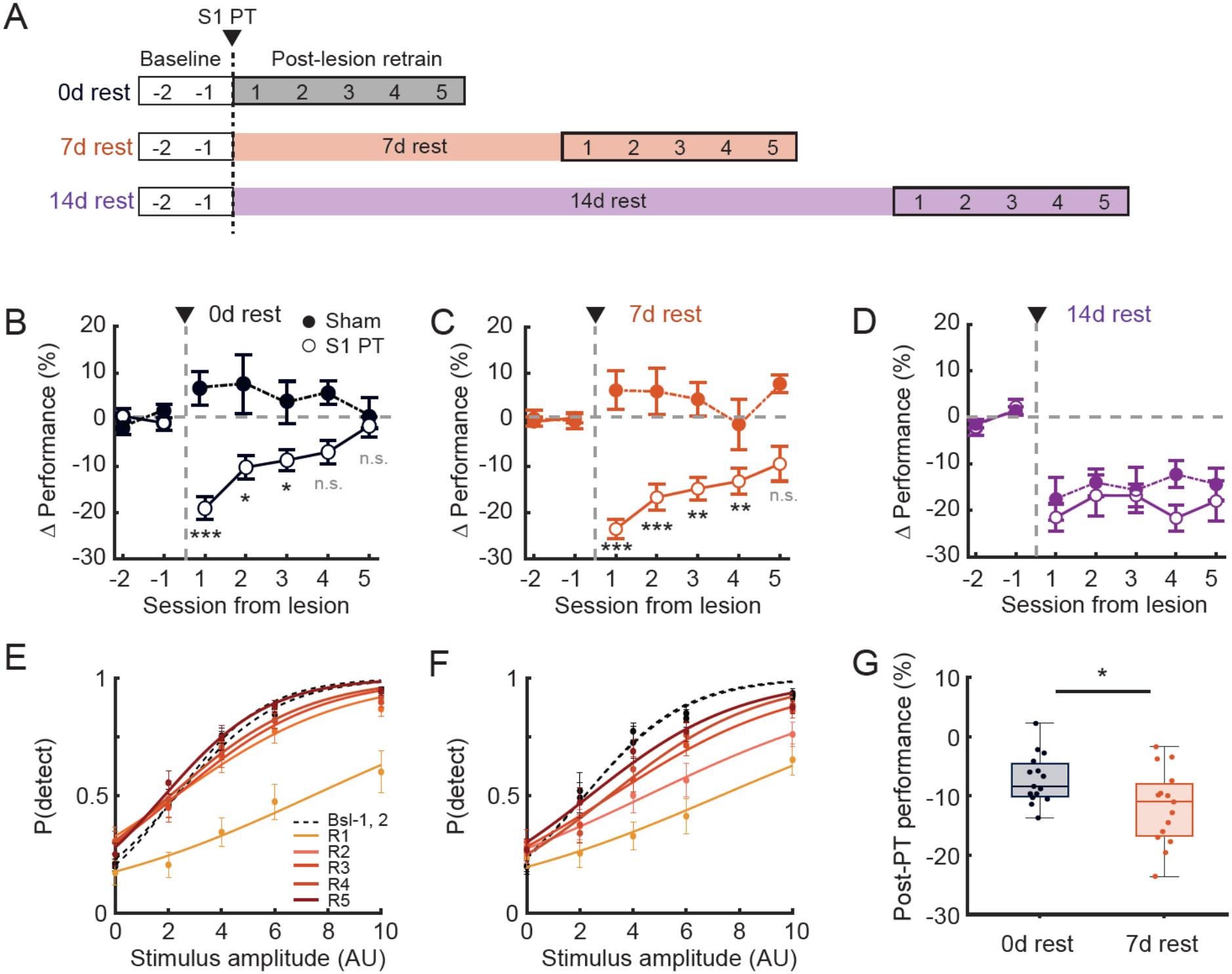
Longer periods of rest after S1 photothrombosis reduces tactile recovery. **A,** Post-stroke retraining timelines. After two days to establish pre-lesion baseline performance, subjects received targeted photothrombosis (PT) in S1. Animals were given 0, 7, or 14 days of rest before resuming retraining for 5 sessions (R1-R5). **B**, Percentage change in performance relative to the mean of two pre-lesion baseline sessions for S1-lesioned mice with 0 days of rest (open circles, n = 15, same data as Figure 1E) and sham-lesioned controls (filled circles, n = 5). **C**, similar to **B** for 7 days of rest after PT (open orange circles; R1-R5: significant difference from baseline, p = 3.00 x 10^-4^, 6.00 x 10^-4^, 2.10 x 10^-3^, 5.80 x 10^-3^, 0.365; Bonferroni corrected two-sided Wilcoxon signed-rank test, n = 15 mice) and sham lesioned animals (filled orange circles, n = 4). **D,** Percentage change from baseline performance after 14 days of rest after PT (open purple circles, n = 9) and sham-lesioned animals (filled purple circles, n = 6). No difference in impairment between lesioned and sham animals. **E,** Psychometric performance of 0-day rest PT-lesioned animals over two baseline (Bsl) sessions and five sessions of retraining (R1-R5). Lines are logistic fits to average probability of detection (P(detect)) across stimulus amplitudes. **F,** Same as in E, but for the PT-lesioned 7-day rest group. **G**, Average post-lesion performance (% change from baseline) across all retraining days (R1-R5) for the 0-day rest (n =15) vs. 7-day rest groups (n = 15; *p = 0.042 two-sided Wilcoxon rank-sum test). All data are shown as mean ± SEM; *p < 0.05, **p<0.01, ***p<0.001; n.s.: p ≥ 0.05.

To control for behavioral changes that may occur due to prolonged task disengagement, we tested sham-lesioned control mice after 0, 7, or 14-day rest periods. Sham mice showed no significant impairment after 0 or 7 days of rest (**Figure 2B, C**; sham mice: 0-day rest, n = 5; 7-day rest, n = 4). However, after 14 days of rest, even sham mice exhibited a decline in performance that persisted across five retraining days, with performance comparable to that of the PT-lesioned 14-day rest group (**Figure 2D**, sham: n = 6; PT-lesioned: n = 9 mice).

To assess whether prolonged breaks from training simply made animals less motivated, we compared lick response frequencies before and after the rest period. Neither the 7-day nor 14-day rest group significantly altered their lick response frequencies, consistent with similar levels of motivation to perform the task (**Supplemental Figure 4A, B;** lick events defined as the sum of hits, false alarms, and premature licking before the trial start). We also tracked animal weights to determine if weight gain during the extended rest period could explain the decreased performance. However, no differences in body weight before and after rest were detected for sham or PT-lesioned groups (**Supplemental Figure 4C, D**). Thus, behavioral impairment could not be readily explained by these measures of thirst or task engagement. However, because we could not distinguish the effects of PT from prolonged task disengagement in the 14-day rest group, we restricted subsequent analyses to the 0- and 7-day rest groups.

For both the 0- and 7-day rest groups, detection performance was significantly impaired on R1 (**Figure 2B, C**; percent change from baseline for R1: 0-day rest: -15.43 [-18.26, - 7.41] %; ***p = 3.10 x 10^-4^, n = 15 mice; 7-day rest: -18.95 [-21.76, -16.80] %, ***p = 3.00 x 10^-4^, n = 15 mice; two-sided Wilcoxon signed-rank test with Bonferroni correction; median [Q1, Q3]). The extent of initial impairment (baseline to R1 performance) did not differ significantly across rest groups (p = 0.106, two-sided Wilcoxon rank-sum). Thus, despite an additional 7 days between PT and retraining, mice exhibited a similar level of initial impairment on R1 to the 0-day rest group, suggesting that behavioral recovery was rehabilitation-dependent rather than occurring spontaneously over time^43^.

Although initial impairment did not significantly differ between the 0- and 7-day rest groups, their performance during subsequent retraining days differed. Whereas mice trained after 0 days of rest were no longer significantly impaired by R4 (**Figure 2B**; same data as **Figure 1F**), animals given 7 days of rest remained significantly below baseline performance until R5 (**Figure 2C**; average baseline vs. R1, ***p = 3.00 x 10^-4^; R2, ***p = 6.00 x 10^-4^; R3, **p = 2.10 x 10^-3^; R4, **p = 5.80 x 10^-3^; R5, p = 0.365; n = 15; two-sided Wilcoxon signed-rank test with Bonferroni correction). Consistent with these results, psychometric curves appeared to return toward baseline performance more rapidly in the 0-day rest group (**Figure 2E**) compared to the 7-day rest group (**Figure 2F**). Across five post-lesion retraining sessions, overall performance was significantly lower in the 7-day rest group (**Figure 2G**, p = 0.042, two-sided Wilcoxon rank-sum test, n = 15 mice per group). Together, these results suggest that delayed retraining after S1 stroke resulted in poorer overall tactile detection performance during the recovery period.

### Post-stroke tactile recovery window is sex dependent

Notably, behavioral recovery assessed on R5 post-lesion was significantly more variable in the 7-day rest group than in the 0-day rest group (standard deviation: 7-day rest, 11.03% vs. 0-day rest, 6.84%; Brown-Forsythe test, p = 0.029, n =15 mice per group), suggesting greater heterogeneity in recovery after delayed retraining. We next examined whether biological sex contributed to this difference.

For the 0-day rest group, recovery trajectories did not differ by sex (**Figure 3A-C**; LME, sex × session interaction; F(4,60) = 0.88, p = 0.483). Consistent with this, male and female performance did not differ on any individual retraining day (R1-R4, p = 1.00; R5, p = 0.76, two-sided Wilcoxon rank-sum test with Bonferroni correction). In contrast, for the 7-day rest group, male and female recovery trajectories significantly diverged (**Figure 3D**; LME, sex × session interaction F(4,60) = 3.31, p = 0.016). Although initial impairment on R1 was comparable between sexes, females gradually recovered over five retraining days (**Figure 3D, E**), whereas males showed minimal recovery during the same timeframe (**Figure 3D, F)**. Consistent with these findings, the full LME revealed a significant three-way interaction between rest group, session, and sex (F(4, 120) = 3.38, p = 0.012). By R5, performance also differed significantly between males and females (p = 0.031, two-sided Wilcoxon rank-sum test). Together, these findings indicate that the effect of rest duration on recovery differed by sex.

**Figure 3.**
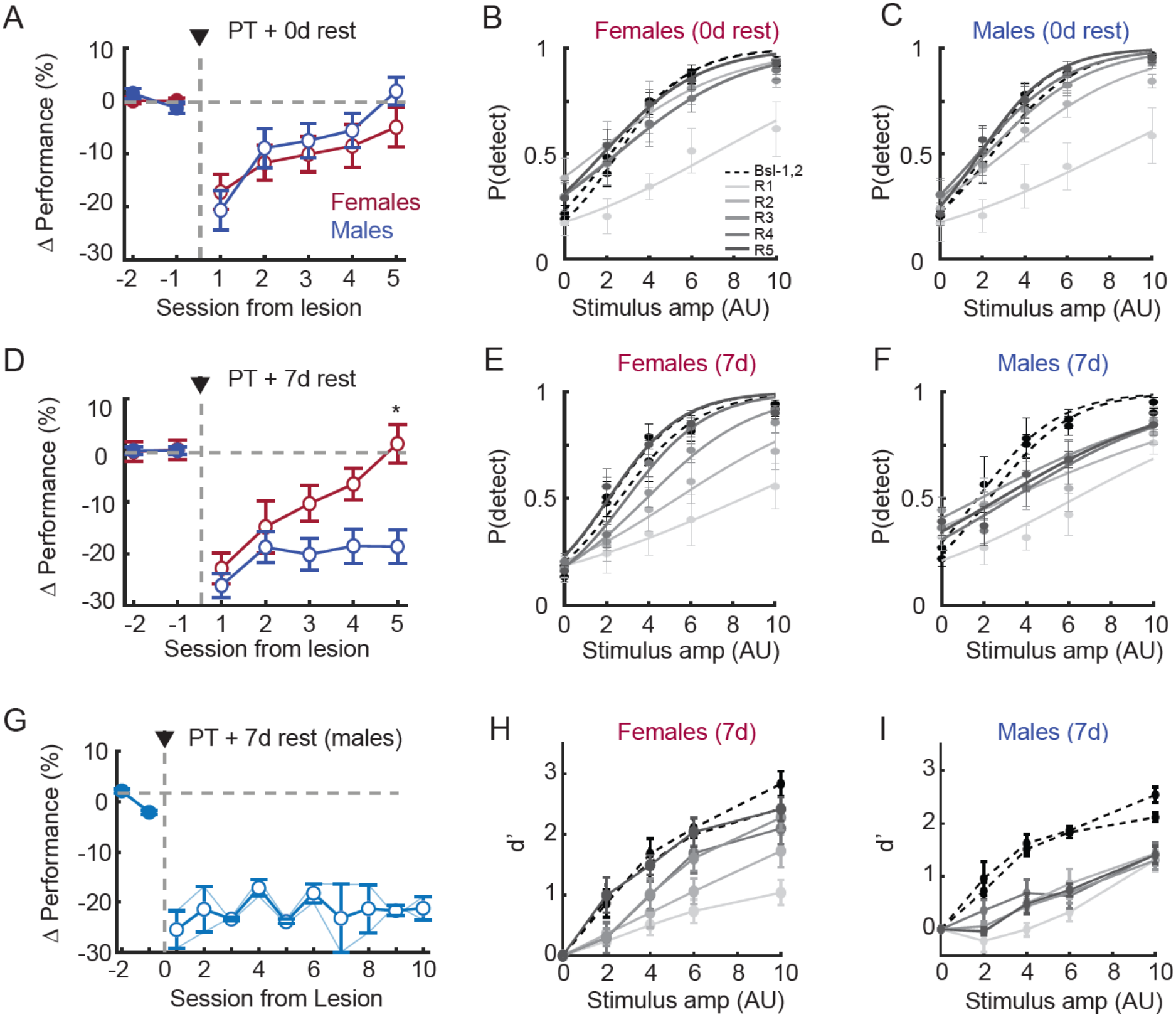
Females maintain recovery capacity for longer periods than males. **A,** Percent change from baseline performance for in the 0-day rest group by sex (n = 7 females; n = 8 males), no significant difference in recovery trajectories between male and female mice (LME, sex × retraining day interaction; F(4,60) = 0.88, p = 0.483). **B,** Psychometric performance across two pre-lesion baseline (Bsl) sessions and five post-lesion sessions (R1-R5) for 0-day rest group females. **C**, Same as in **B**, for 0-day rest group males. **D,** Percent change from baseline performance for the 7-day rest period group separated by sex (n = 8 females, n = 7 males), divergence of recovery trajectories was significant between sexes (LME, sex × session interaction F(4,60) = 3.31, p = 0.016); R5 female vs male performance *p = 0.031, Wilcoxon rank-sum test with Bonferroni correction). **E,** Psychometric performance across two pre-lesion baseline (Bsl) sessions and five post-lesion sessions (R1-R5) for 0-day rest group females. **F**, Same as in **E**, for PT-lesioned males with 7 days of rest. **G,** Percent change from baseline performance for n = 2 male animals in the 7-day rest group that were trained for 10 sessions post-lesion as opposed to 5. No recovery was observed. **H,** D-prime is shown for 7-day rest females for baseline – R5 across all stimulus amplitudes used as a normalized performance measure. **I,** same as in **H,** but for 7-day rest males. All data are shown as mean ± SEM; *p < 0.05.

To assess whether S1-lesioned males in the 7-day rest group might recover with extended retraining, we continued retraining two of the male mice for a total of ten sessions (**Figure 3G**, n = 2), but neither mouse showed appreciable improvement. Notably, this extended 10-day retraining period exceeded the median number of sessions required for naïve mice to learn the task (7 sessions; **Supplemental Figure 1B**), which did not significantly differ between males and females (n = 26 males, n = 32 females; p = 0.242, two-sided Wilcoxon rank-sum test).

Examination of psychometric performance across stimulus amplitudes suggested that females showed progressive increases in hit rates (correct lick responses to stimulus presence) across stimulus amplitudes while maintaining steady false alarm rates (incorrect licks to no-stimulus) across retraining days (**Figure 3E**, **Supplemental Figure 1C, D**). While overall hit rates were reduced across stimulus trials in males, impaired performance was not simply due to a decrease in overall responsiveness, since false alarm rates increased after PT (**Figure 3F**, **Supplemental Figure 1D**). To normalize for differences in false-alarm rates, we quantified sensitivity using d-prime (d’), which measures the behavioral discriminability of each stimulus amplitude from the absence of a stimulus (amplitude 0). Females showed progressive recovery in d’ across retraining days (**Figure 3H**), whereas d’ remained markedly reduced in males (**Figure 3I**). Thus, the persistent performance deficit in males reflected limited recovery of tactile discriminability rather than an overall failure to respond.

The sex differences in tactile recovery observed in the 7-day rest group were not readily explained by systematic differences in lesion size. Postmortem histological analysis did not reveal significant differences in lesion location (**Supplemental Figure 2E**) or volume (**Supplemental Figure 2F**) between males and females. Furthermore, neither initial impairment nor subsequent recovery was significantly correlated with final lesion volume for either sex (**Supplemental Figure 2H**, lesion volume vs. R1 impairment: females r = 0.690, p = 0.069; males r = - 0.071, p = 0.906; lesion volume vs. R5 recovery: females r = - 0.107, p = 0.808; males r = 0.464, p = 0.302; two-sided Spearman correlation).

S1 lesions are known to induce secondary thalamic degeneration within 7 days^52–54^. We therefore asked whether sex differences in recovery in our 7-day rest group may be due to differences in the extent of thalamic degeneration. Axon and neuronal degeneration in the thalamus are associated with reactive astrogliosis that can be assessed by immunostaining against glial fibrillary acidic protein (GFAP). Strong GFAP immunoreactivity was visible in ipsilesional somatosensory thalamic nuclei (VPM and POm), but no differences were detected between males and females (**Supplemental Figure 3C**, n = 8 females, n = 7 males, p = 0.296, two-sided Wilcoxon rank-sum test).

Thus, the sex-dependent differences in behavioral recovery were not readily explained by differences in lesion volumes or thalamic astrocytic reactivity assessed after behavioral testing. However, because histological assessments were performed after completion of behavioral retraining, we cannot exclude sex differences in the initial extent of acute injury after PT.

Together, these findings suggest that males exhibit a reduced capacity for behavioral recovery compared with females when retraining is delayed by 7 days after ischemic injury.

### Prolonged capacity for recovery in females is dependent on estrogen receptor signaling

Estrogen signaling has a well-established neuroprotective role following ischemic injury, but its contribution to rehabilitation-dependent recovery remains poorly understood. To directly assess whether the prolonged recovery capacity observed in females was dependent on estrogen signaling, we tested the effects of pharmacologically disrupting estrogen signaling in females given 7 days of rest after stroke. In a new cohort of female mice, we administered a selective estrogen receptor antagonist/degrader (ICI 182,780; (ICI)) that blocks estrogen receptor signaling. To establish sustained suppression of estrogen receptor signaling, daily ICI treatment began five days prior to PT and continued throughout behavioral testing (**Figure 4A**). Treatment with ICI alone prior to PT did not impair performance (**Figure 4B**, five days before PT, n = 6 females). On the first retraining day after PT and 7 days of rest, both ICI-treated and untreated females were similarly impaired (**Figure 4C**, R1: p = 1.00, two-sided Wilcoxon rank-sum, untreated females n = 8, same data as in **Figure 3D**, shown for comparison). However, ICI-treated females showed minimal signs of post-stroke recovery across the five retraining days (**Figure 4C-D**). Recovery trajectories significantly diverged between ICI-treated and untreated females (**Figure 4C**, LME, treatment × day p = 6.20 x 10^-4^, n = 6 ICI-treated, n = 8 untreated females). Differences in performance became significant by R3 and persisted through R5 (R3, p = 0.013; R4, p = 6.70 x 10^-3^; R5, p = 3.30 x 10^-3^, two-sided Wilcoxon rank-sum tests with Bonferroni correction for R1-R5). Performance on R5 significantly differed between untreated PT and ICI + PT treated female mice (**Figure 4E**; **p = 0.002, n = 8 PT, n = 6 ICI, two-sided Wilcoxon rank-sum with Bonferroni correction). We did not detect a significant difference in lesion size or location that could account for these differences in recovery (**Figure 4F-G**).

**Figure 4.**
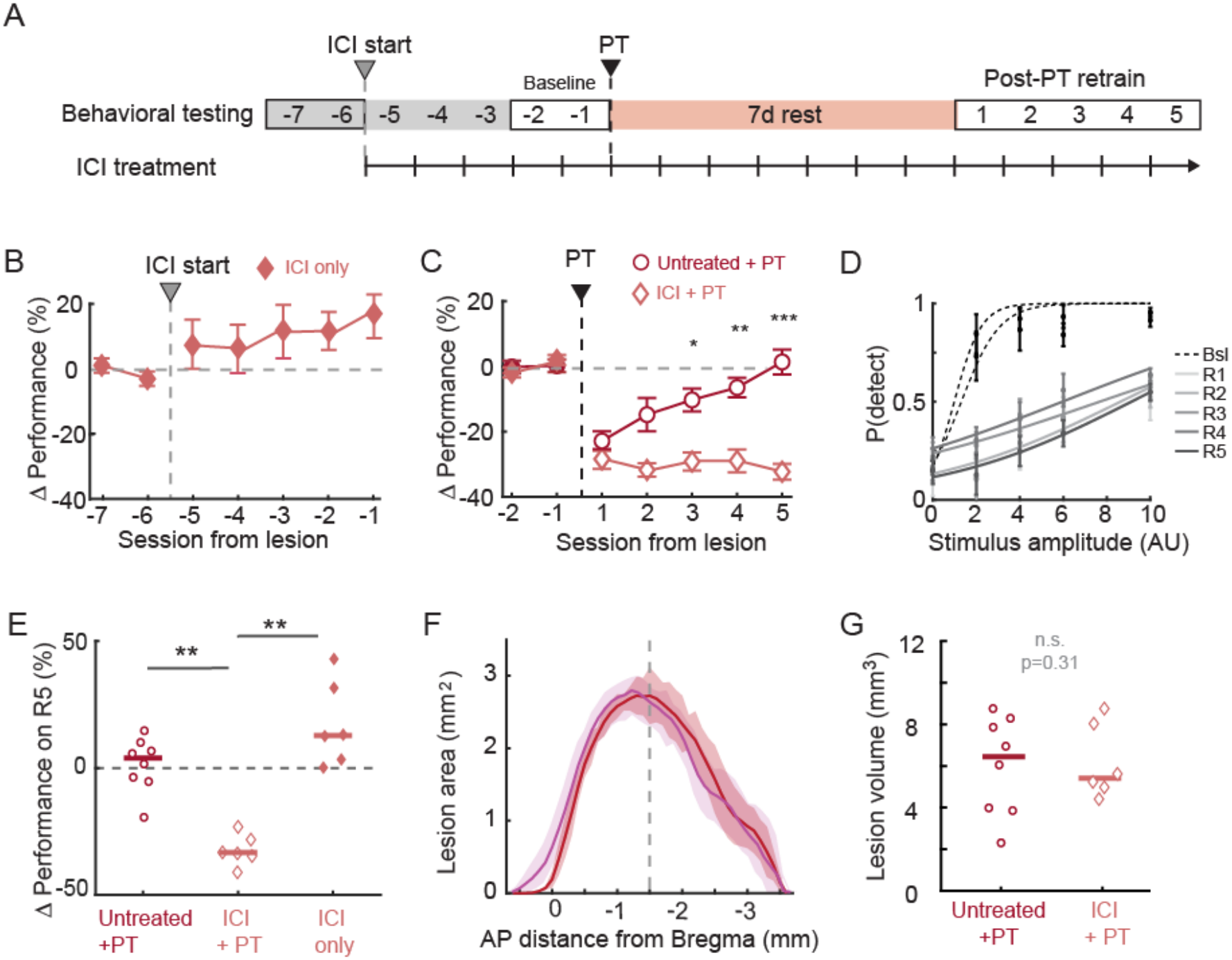
Prolonged recovery capacity in females depends on estrogen signaling. **A**, Experiment timeline: daily ICI administration began five sessions prior to PT and continued throughout the 7-day rest period and five sessions of retraining. **B,** Behavioral performance (% change from baseline) before and after ICI treatment, delivered daily for five sessions prior to PT lesions (n = 6 females). **C**, Behavioral recovery following PT in ICI-treated (n = 6 females, filled diamonds) and untreated females (n = 8, open circles, same data as Figure 3D), all subjected to 7 days of rest before retraining. Recovery trajectories significantly differed between groups (LME, treatment × session interaction, p = 6.20 × 10^-4^). Between-group comparisons revealed significant differences at R3-R5 (R1 p = 1.00, R2 p = 0.146, R3 *p = 0.013, R4 **p = 6.70 x 10^-3^, R5 ***p = 3.30 x 10^-3^; two-sided Wilcoxon rank-sum tests with Bonferroni correction). **D,** Psychometric performance of ICI-treated females for two baseline sessions pre-lesion (Bsl) and five retraining days post-PT (R1-R5). **E**, Change in performance on R5 for PT-lesioned, untreated (PT+ ICI-); PT-lesioned, ICI-treated (PT+ ICI+); unlesioned, ICI-treated (PT- ICI+) (**p = 0.002 (PT+ ICI-/PT+ ICI+), **p = 0.006 (PT+ ICI+/ PT- ICI +), n = 8, 6, 6 females, respectively; two-sided Wilcoxon rank-sum with Bonferroni correction). **F-G,** Quantification of PT lesion size in untreated (red; n = 8) and ICI treated (pink; n = 6) female mice. **F,** Lesion area measured from coronal histology sections (100 µm thickness) along the anteroposterior (AP) axis relative to Bregma. Dotted line indicates the PT target (1.5mm posterior to Bregma). **G,** Total lesion volumes calculated for each mouse. Lesion volumes did not significantly differ between untreated and ICI-treated females (p = 0.31; two-sided Wilcoxon rank-sum test). All data are shown as mean ± SEM; *p < 0.05, **p<0.01, ***p<0.001; n.s.: p ≥ 0.05; PT, photothrombosis; ICI, estrogen receptor antagonist.

Overall, our results demonstrate that the capacity for retraining-mediated tactile recovery following ischemic injury in S1 is time- and sex-dependent, with estrogen receptor signaling contributing to the prolonged recovery capacity observed in females.

## Discussion

Sex differences in the risk of stroke, post-stroke rehabilitation, and functional outcomes have been extensively reported, yet specific rehabilitation strategies that account for these differences remain limited^20,55,56^. Importantly, although previous work has established a critical window of heightened responsiveness to rehabilitation after stroke, whether the duration of this window differs by sex remains unclear. Here, we demonstrate that the timing of the post-stroke recovery-permissive window after ischemic injury in S1 differs significantly between males and females. Whereas both sexes similarly recovered if retraining began on the day after PT, females--but not males--retained the capacity to recover after a 7-day delay in retraining. Furthermore, pharmacological disruption of estrogen receptor signaling abolished this enhanced recovery in females, suggesting that the post-stroke recovery window is regulated by estrogen receptor signaling in females. Accounting for sex-dependent difference in recovery timing may inform future development of more targeted rehabilitation strategies following stroke.

### Somatosensory vs. motor recovery windows

Our results demonstrate that the capacity for tactile behavioral recovery depends on the timing of post-stroke retraining, consistent with previous reports for skilled motor tasks following ischemic injury in motor cortex^10,51,57^. These studies tested skilled forelimb reach-to-grasp tasks in rodents to show that rehabilitation initiated within the first few days after stroke resulted in greater recovery than rehabilitation initiated after delays of 7 days or longer. Our results extend these findings to the tactile sensory domain. Unlike skilled forelimb tasks, which depend on sensory feedback and motor coordination, our whisker-mediated detection task enables precise control of tactile stimulation timing and amplitude without requiring skilled motor function. Somatosensory and motor systems are intricately linked, and both are required for functional recovery of fine motor control. Determining whether sensory and motor recovery follow distinct or overlapping timelines and mechanisms remains an important question for future work^35^.

Notably, many of these studies that established the post-stroke critical window in animal models were restricted to male subjects. The 7-day window reported for motor recovery is strikingly similar to the tactile recovery window we observed in males. In contrast, females retained the capacity for tactile recovery despite the same delay in retraining. Whether similar sex differences also exist in skilled motor recovery remains to be determined.

Previous work examining experience-dependent plasticity after PT in whisker S1 found that forced-use rehabilitation was mediated by enhancement of existing cortical connections in neighboring cortical regions, without evidence of de novo functional remapping^58^. In contrast to the focal, single-barrel lesions used in Zeiger et al. (0.5mm), our lesions encompassed a substantially larger region of whisker S1 (∼3 mm), extending well beyond the C2 whisker representation. Recovery following our extensive cortical lesions may occur via more distally located cortical areas or subcortical circuits. Identifying the circuits that support this recovery, and how neural plasticity is regulated by rehabilitation timing, remains to be determined.

### Prolonged breaks from behavioral training impair task performance independently of cortical injury

Unexpectedly, after 14 days of rest, our sham-operated control animals showed substantial impairment, persisting across five retraining days (**Figure 2D**). This suggests that prolonged interruptions in task engagement can compromise behavioral performance, independent of cortical injury. This decline in performance was not accompanied by changes in body weight or overall licking frequency (**Supplemental Figure 4B, D)**, and we did not find sex differences in performance among sham-operated animals in either the 7- or 14-day rest groups (**Supplemental Figure 4E-F**) suggesting that gross differences in motivation or task engagement were unlikely to explain our results. Further investigation is needed to assess whether prolonged behavioral inactivity might lead to changes in response strategy or maintenance of previously learned sensorimotor associations.

The effects of prolonged rest could therefore not be distinguished from effects of S1 injury in the 14-day rest groups. A consequence of this phenomenon was that we were unable to pinpoint when the post-stroke window for recovery in females closes. Testing intermediate timeframes may help better define the duration of the female recovery window.

### Estrogen receptor signaling and experience-dependent post-stroke recovery

Numerous studies have established that estrogen signaling helps reduce infarct size acutely after experimental ischemic stroke induction^27,28,30,59^, potentially through modulation of inflammatory and apoptotic pathways^60^. In our study, we did not observe differences in lesion size between sexes (**Supplemental Figure 2C, F**) or between ICI-treated and untreated females (**Figure 4G**). We also found no significant correlation between lesion volume and either initial impairment (R1) or subsequent recovery (R5) in the 0- or 7-day rest groups (**Supplemental Figure 2G, H**). Although differences in lesion size do not readily account for the differences in behavioral recovery, histological analyses were performed after completion behavioral retraining and may not reflect the extent of the acute ischemic injury. Importantly, ICI treatment abolished the prolonged responsiveness to behavioral retraining in females after 7 days of rest. Given estrogen’s established role in regulating synaptic plasticity during developmental critical periods^61^, similar signaling mechanisms may contribute to post-stroke recovery. Thus, while our findings are consistent with estrogen receptor signaling contributing to the maintenance of a recovery-permissive state after initial injury, the underlying mechanisms remain to be elucidated.

### Implications for targeting estrogen signaling

Although estrogen has shown promising neuroprotective effects in preclinical stroke models^27–31^, clinical trials of systemic hormone therapy have failed to demonstrate a protective effect against stroke and, under some conditions, have reported an increased risk of stroke and other cardiovascular events^32,33,62^. The effects of estrogen in animal models have also been found to be age-dependent, with estrogen treatment reducing infarct volume in adult female rats but increasing it in reproductively senescent females^63^. Given the widespread effects of estrogen, identifying the downstream signaling pathways that mediate prolonged responsiveness to rehabilitation in females may reveal more selective therapeutic targets for enhancing recovery after stroke. Our established stroke and behavioral recovery paradigm provide a robust framework for identifying and testing these candidate pathways.

Together, our findings demonstrate that the window for effective post-stroke rehabilitation following S1 injury differs between males and females, and that the prolonged capacity for recovery in females is dependent on estrogen receptor signaling. Estrogen receptor signaling may regulate the temporal window for rehabilitation-dependent recovery, beyond its established role in acute neuroprotection. Identifying the mechanisms that underlie this sex-dependent responsiveness to rehabilitation may inform novel approaches for understanding and potentially extending the window for rehabilitation-dependent recovery after ischemic injury.

## Acknowledgements.

We thank A. Nam for assistance with calibrating the photothrombosis parameters; B. George for assistance with the behavioral setup; G. Wittenberg and D. Weber for feedback during the development of the project; and S. Caldas Martinez for feedback on the manuscript. This work was supported by the Shurl and Kay Curci Foundation (YKH), NIH 1T32NS126122 (RF), Pennsylvania Space Grant Consortium (MM), and Carnegie Mellon Summer Undergraduate Research Fellowship (MM).

## Author Contributions

RF and YKH conceived the experiments, analyzed data, and wrote the manuscript. MM performed histology, immunohistochemistry, image analysis, video tracking, and analysis of whisker movements during behavior. RF, MM, and JH performed and analyzed behavioral experiments.

## Disclosures

The authors declare no competing interests.

---

**Supplemental Table 1.** All animals used in the study and age at photothrombosis or sham surgery.

| **Experiment** | **sex** | **Animal ID** | **Age at surgery (postnatal day)** | **Experiment** | **sex** | **Animal ID** | **Age at surgery (postnatal day)** |
|---|---|---|---|---|---|---|---|
| **0d rest, PT** | F | Charcoal | 150 | **14d rest, PT** | M | *Bagel | 171 |
|  | M | Clark | 121 |  | F | Bellsprout | 195 |
|  | M | Delta | 163 |  | F | Doudna | 137 |
|  | M | Epsilon | 163 |  | F | Hedy | 147 |
|  | F | Fire | 150 |  | M | Jayce | 196 |
|  | M | Fred | 104 |  | M | Pidgeot | 147 |
|  | M | Gamma | 165 |  | M | Raichu | 177 |
|  | M | Garbanzo | 175 |  | F | Rosalind | 148 |
|  | F | Marsh | 192 |  | M | Victor | 182 |
|  | M | Mozart | 176 | **7d PT + ICI** | F | Belinda | 175 |
|  | F | Razzle | 193 |  | F | Pons | 175 |
|  | F | Rosie | 162 |  | F | Raphe | 175 |
|  | F | Snow | 150 |  | F | Saffron | 246 |
|  | M | Tony | 124 |  | F | Sumac | 249 |
|  | F | Tundra | 245 |  | F | Thyme | 241 |
| **7d rest, PT** | F | Ariel | 138 | **Sham, 0d-rest** | M | *Bagel | 162 |
|  | M | Blastoise | 147 |  | F | Brownie | 166 |
|  | F | Creampuff | 169 |  | M | *Dawn | 199 |
|  | F | Eevee | 210 |  | M | Mango | 177 |
|  | M | Geodude | 228 |  | F | Blueberry | 167 |
|  | M | Gold | 129 | **Sham, 7d-rest** | M | Berlloz | 203 |
|  | M | Granola | 150 |  | M | Bronze | 136 |
|  | F | Joann | 237 |  | F | Charlotte | 109 |
|  | M | Nacho | 155 |  | F | Louisa | 137 |
|  | F | Prairie | 218 | **Sham, 14d-rest** | F | Amethyst | 211 |
|  | F | Savannah | 218 |  | M | *Dawn | 210 |
|  | F | Starmie | 169 |  | F | Jade | 209 |
|  | M | Taco | 149 |  | F | Ruby | 209 |
|  | M | Tourmaline | 128 |  | M | Sushi | 172 |
|  | F | Violet | 137 |  | M | Twilight | 210 |

\*Bagel and Dawn were used for two experiments

**Supplemental Figure 1.**
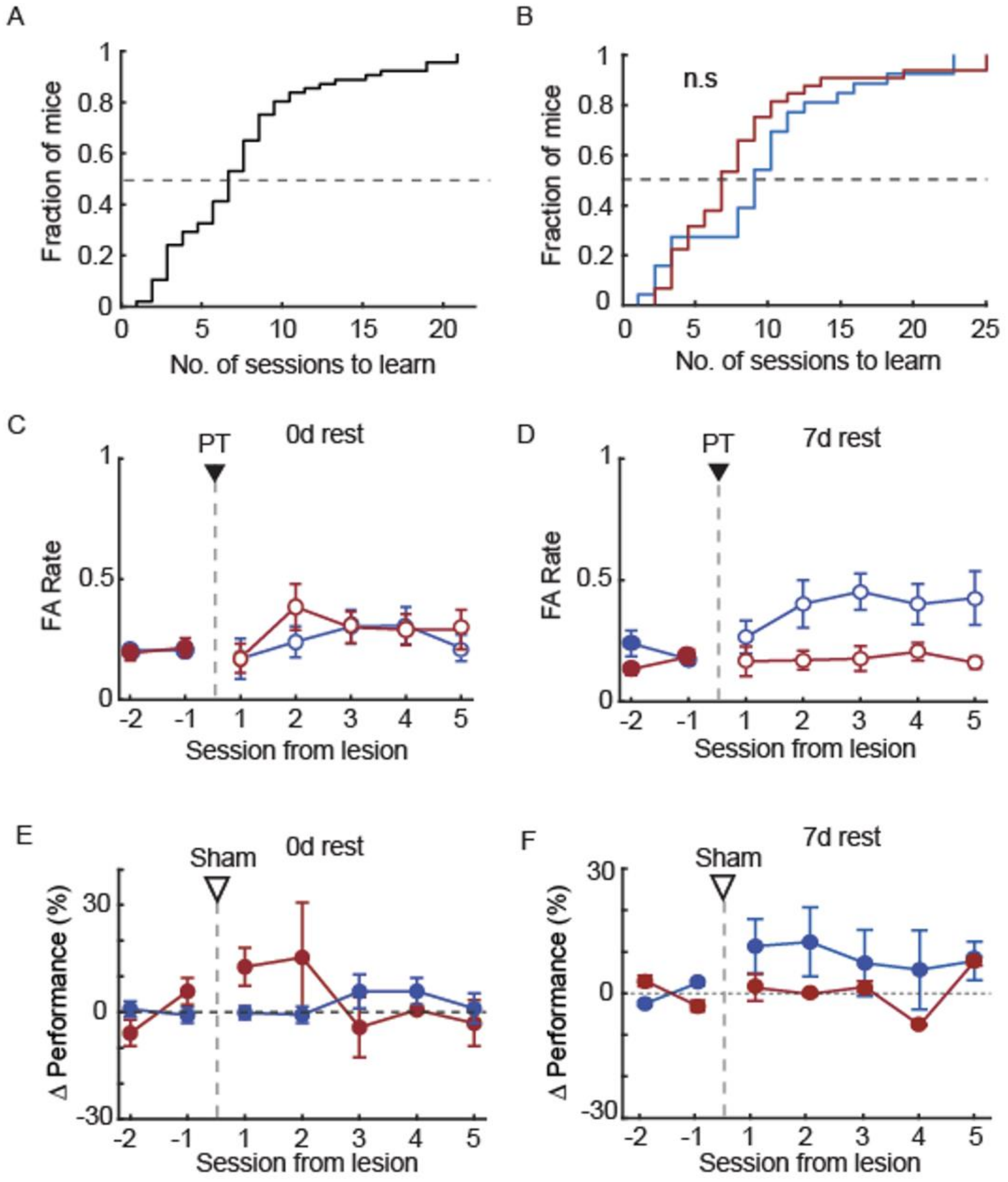
Comparison of 0- and 7-day rest behavior. **A,** Cumulative distribution of the number of training sessions required to reach learning criterion, defined as 2 consecutive sessions at ≥75% correct performance, n = 57 mice used in the study. **B,** Same as in **A**, separated by sex (n = 32 females, red; n = 26 males, blue; p = 0.242, two-sided Wilcoxon rank-sum test). **C,** False alarm rates for 0-day rest group (n = 7 females, 8 males), and **D,** 7-day rest group (n = 8 females, 7 males)**. E,** Change from baseline performance for sham-lesioned controls in the 0-day rest group (n = 2 female, 3 males) and **F,** 7-day rest group (n = 2 females, 2 males). All data are shown as mean ± SEM; n.s., p ≥ 0.05.

**Supplemental Figure 2.**
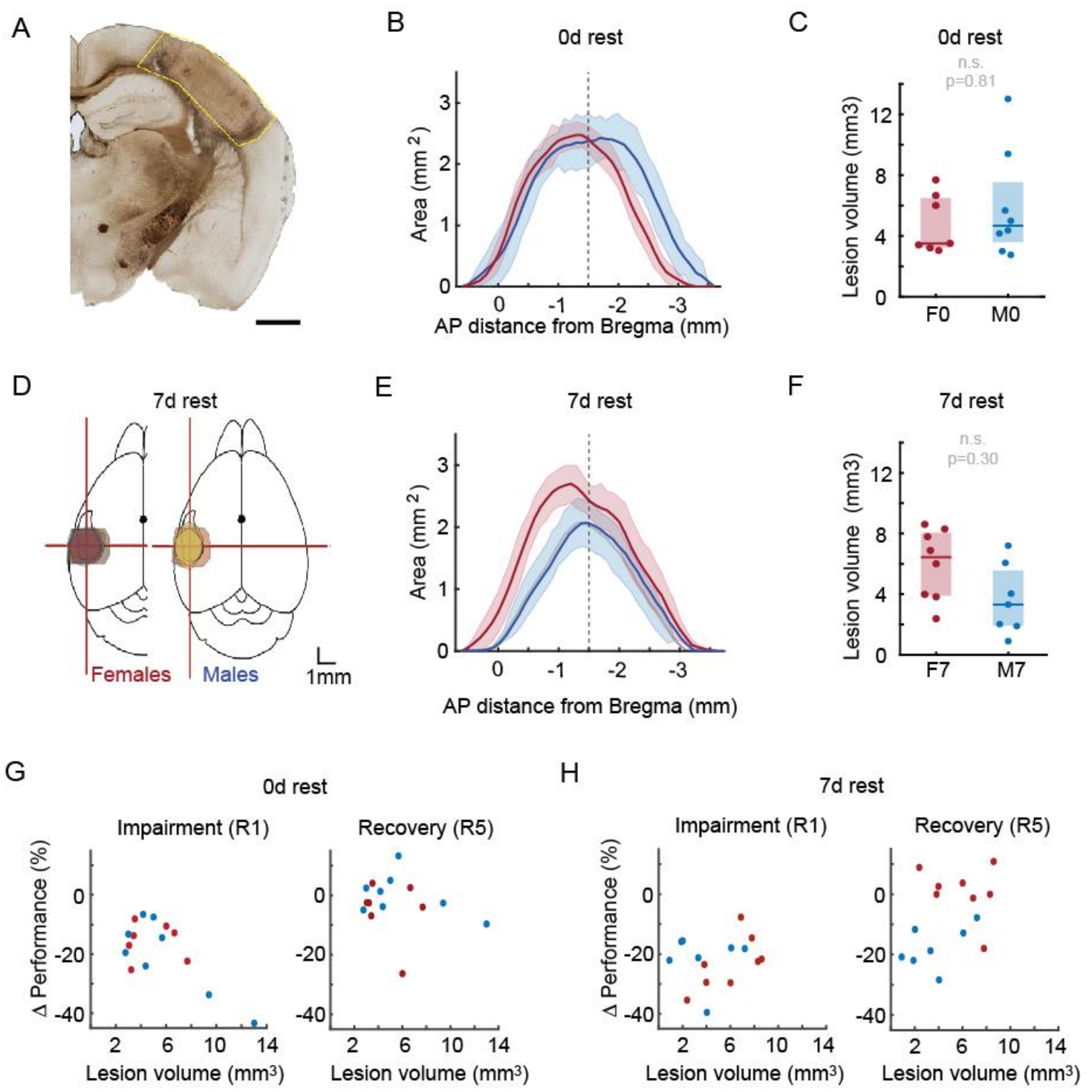
Lesion histology and quantification. **A**, Representative brightfield image of an S1 photothrombotic (PT) lesion illustrating the region of interest (ROI) used to quantify lesion area. **B-C,** Quantification of lesion location and size in the 0-day rest group (n = 7 females, 8 males). **B,** Lesion areas across 100 um-thick coronal sections along the anteroposterior (AP) axis relative to bregma; the AP position of maximal lesion area did not significantly differ between females and males (0d-rest, p = 0.633, two-sided Wilcoxon rank-sum test). **C**, Calculated total lesion volumes in 0d-rest females vs. males (p = 0.81; two-sided Wilcoxon rank-sum test). **D-F**, Quantification of S1 PT lesions in the 7-day rest group (n = 8 females, 7males). **D,** Lesion locations; shaded regions indicate individual lesions overlaid on a schematic of the mouse brain; crosshairs indicate the stereotactic coordinates used to target whisker S1 (-1.5mm posterior and 3.5mm lateral to Bregma). **E,** Measured lesion area per section across the AP axis; the AP position of maximal lesion area did not significantly differ between females and males (7d-rest, p = 0.841; two-sided Wilcoxon rank-sum test). **F,** Total lesion volumes for animals in the 7-day rest group (p = 0.30, two-sided Wilcoxon rank-sum test). **G-H**, Relationship between lesion volume and initial impairment (R1) or recovery (R5) relative to baseline for the **G,** 0d-rest group, or **H**, 7d-rest group. No significant correlations were detected (p> 0.05, two-sided Spearman correlation tests, separately for males, females, or sexes combined). Lines and shaded regions indicate mean ± SEM; boxplots show median and interquartile range; n.s., not significant; scale bars: 1mm.

**Supplemental Figure 3.**
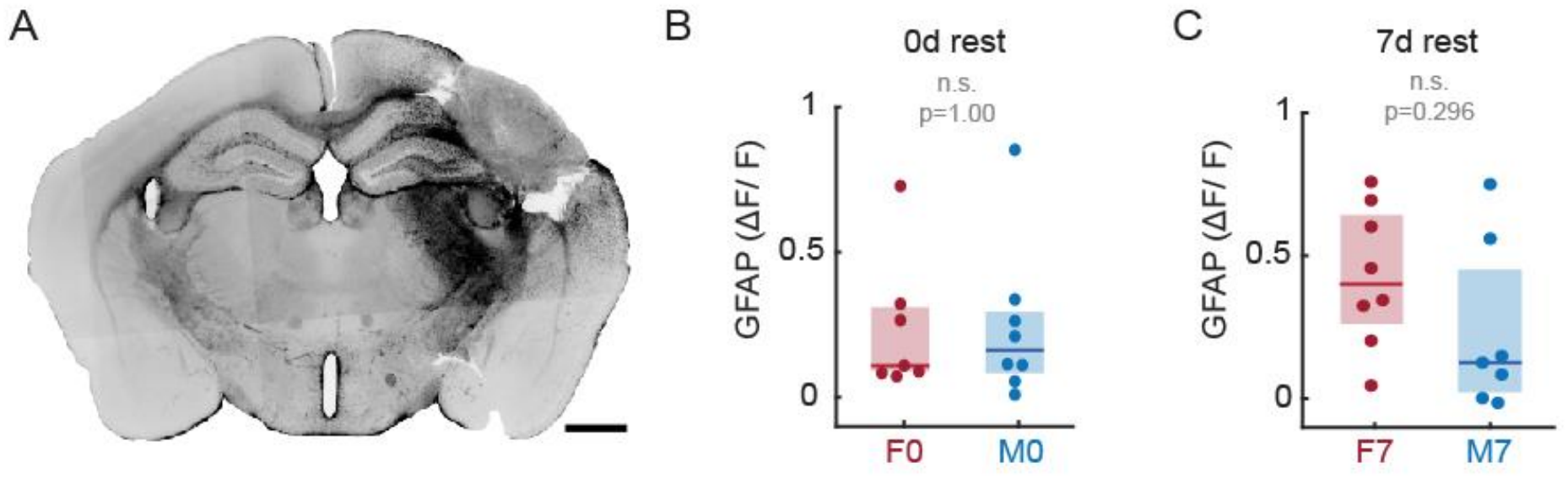
Reactive astrogliosis in the ipsilesional thalamus following S1 photothrombosis in the 7d rest group. **A,** Representative histology example showing GFAP immunoreactivity in the ipsilesional somatosensory thalamic nuclei (POm and VPM); **B-C,** Quantification of GFAP immunofluorescence intensity (normalized difference between ipsi- and contralesional thalamus (DF/F) female (red) vs. male (blue) mice in **B,** immediately retrained group (0-day rest, p = 1.00, two-sided rank-sum test; F0: n = 7 females, M0: n = 8 males) or **C,** 7-day rest group after PT (p = 0.296, two-sided rank-sum test; F7: n = 8 females, M7: n = 7 males). Dots represent individual animals; All data are shown as median and interquartile range; n.s., p ≥ 0.05. Scale bar: 1mm.

**Supplemental Figure 4.**
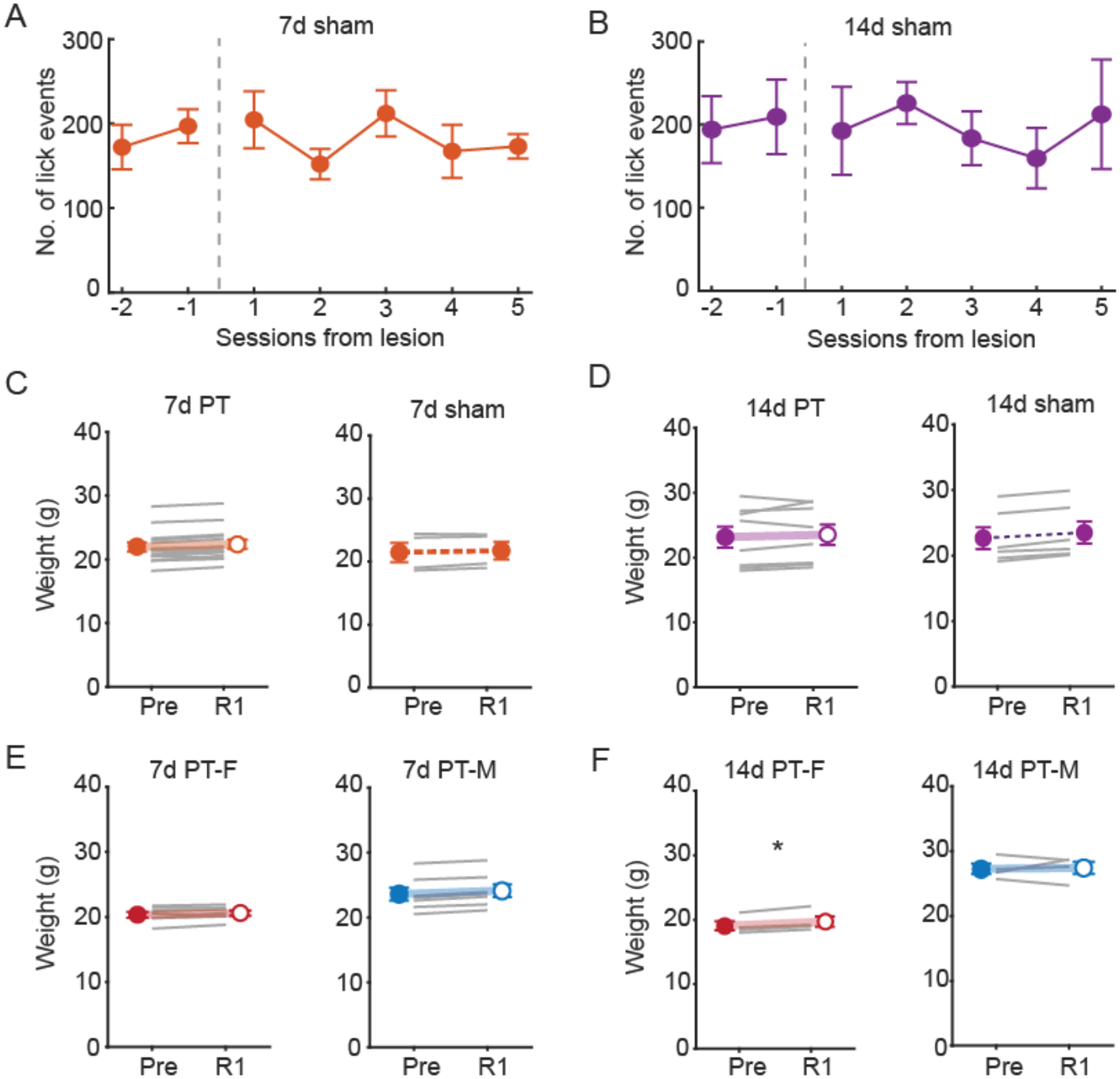
Licking event frequency and weights remain stable before and after rest periods A-B, Number of lick events (combined hit, false alarm, and premature licking before trial start) for **A,** 7-day rest sham-lesioned animals (n = 4; R1, p = 1.00; R2, p = 0.585; R3, p = 1.00; R4, p = 1.00; R5, p = 1.00; pair-wise comparisons with pre-lesion baseline licking, paired t-tests with Bonferroni correction) and **B,** 14-day sham animals (n = 6, R1 p = 1.00, R2 p = 1.00, R3 p = 1.00, R4 p = 1.00, R5 p = 1.00, paired t-tests with Bonferroni correction). **C-F,** Body weights before PT vs. R1 for **C,** 7-day rest for PT-lesioned mice (7d PT, p = 0.120, paired t-test; n = 15 mice) and sham-lesioned mice (7d sham, p = 0.411, paired t-test; n = 4 mice). **D,** Body weights before and after 14-day rest PT-lesioned mice (14d PT, p = 0.311, paired t-test; n = 8 mice) and sham-lesioned mice (14d sham, p = 0.062; paired t-test n = 6 mice). **E-F,** Body weights analyzed separately for females (F) and males (M); **E,** 7-day PT animals (7d PT-F p = 0.095; 7d PT-M, 7; p = 0.078, paired t-test; n = 7 females, n = 8 males) and **F,** 14-day PT (14d PT-F, *p = 0.017; 14d PT-M, p = 0.870, paired t-test; n = 4 females, n = 4 males). All data are shown as mean ± SEM; *p < 0.05.

## Notes

### Competing Interest Statement

The authors have declared no competing interest.

